# A calibrated Mash-distance window for prokaryotic genus delimitation across all type material

**DOI:** 10.64898/2026.12.02.769323

**Authors:** Karel Estrada, Ayixon Sánchez-Reyes

**Affiliations:** Unidad Universitaria de Secuenciación Masiva y Bioinformática, Instituto de Biotecnología, Universidad Nacional Autónoma de México, Av. Universidad 2001, Chamilpa, 62210 Cuernavaca, Morelos, México; Investigador por México-SECIHTI-Instituto de Biotecnología, Universidad Nacional Autónoma de México, Av. Universidad 2001, Chamilpa, 62210 Cuernavaca, Morelos, México

**Keywords:** Genus delineation, Mash distance, Type material, Prokaryotic taxonomy, Species boundaries, Taxogenomics

## Abstract

Prokaryotic genome-based taxonomy has a well-defined operational species boundary, 95 % average nucleotide identity (ANI) (the so-called **‘gold standard’**), but no equivalent for the genus in the alignment-free distances used to screen large genome collections. Here, we calibrated a **genus window in Mash distance** across the entire prokaryotic type material, 30,209 genomes and 4.56 × 10^8^ pairs, using a nearest-neighbor approach. The precision of genus calls forms a plateau of ∼96% under the NCBI labels and ∼99.6% under the GTDB labels between distances of 0.07 and 0.13. Beyond this, each additional genus call costs an order of magnitude more precision. We therefore propose a genus window of 0.043 ≤ d ≤ 0.13. This window remains unchanged when sketch size are multiplied by a factor of 100. When Mash is replaced with an alignment-based ANI or protein sketch, the result lies well within the formal genus criteria (65% AAI and 50% POCP), which are only crossed at d ≈ 0.24–0.33. Relabelling with the GTDB removes 92 % of the residual genus errors, and every error below d = 0.05 is a nomenclatural conflict rather than a failure with metric. Therefore, cross-referencing with the List of Prokaryotic Names with Standing in Nomenclature is always recommended for challenging cases. The same data also serve as validation, placing the 95% ANI species standard at d ≈ 0.043 rather than the established value of 0.05. They also correct the conversion to ANI = 1 − 1.12d. When applied unchanged to an independent revision of the *Fusobacterium* species, the cutoffs reproduce 176 of the 177 corrected species calls. For metagenome bins, the genus window survives to 3.4 % completeness whereas the species cutoff fails at 25 %. The result is stated as a decision rule with an explicit grey zone for arbitration by ANI, AAI or phylogenomics.

## 1. Introduction

Alignment-free genome comparison based on MinHash sketching made all-versus-all comparisons of large genome collections routine, and Mash distance is now widely used as a rapid first step to estimate relatedness (Ondov et al., 2016), including as an exploratory variable to place genomes or assemblies within a taxonomic neighborhood, with sketched reference databases assembled specifically for that purpose (Sánchez-Reyes and Fernández-López, 2024; Abram et al., 2021; Hernández-Salmerón et al., 2023). Turning that distance into a rank-level inference requires thresholds, and two commonly used thresholds in taxogenomics rest on very different foundations. The threshold on 95 % average nucleotide identity is the operational boundary of the prokaryotic species (Konstantinidis & Tiedje (2005); Richter and Rosselló-Móra, 2009; Jain et al., 2018), and Mash distance (d) is often converted to ANI as 1 − d, but this interpretation is generally valid only in the regime of high genomic similarity, where Mash distance shows a near-linear correlation with ANI (typically ANI ≳ 90%) (Ondov et al., 2016). The genus threshold has no equivalent anchor, and cannot have one in the form usually requested, because the genus delineation using nucleotide identity has proven elusive despite some worthy efforts. The formal ‘genome-based’ criteria are average amino acid identity (AAI∼65 %) and percentage of conserved proteins (POCP ∼50 %) (Konstantinidis and Tiedje, 2005; Qin et al., 2014; Barco et al., 2020). Yet, a genus-level boundary in Mash space would be operationally valuable because it enables the same ultrafast pre-screening and neighborhood assignment currently used at the species level, allowing millions of genome comparisons to be reduced to a small set of candidate genera before more expensive phylogenomic, ANI, AAI, or protein-conservation analyses are performed. The closest approximation to a Mash-space genus threshold comes from a study of 11,444 complete bacterial genomes reporting that 92.37 % of congeneric pairs fall between 0.05 and 0.34 (Zhu et al., 2019).

Establishing genomic classification thresholds using Mash presents several methodological challenges. First, a Mash distance threshold is not a property of the data alone. The distance is derived from an estimated Jaccard index over s sampled hashes, so the smallest non-zero Jaccard index that a sketch can express -and therefore the largest distance it can represent- is fixed by ***s***. Published thresholds rarely travel with the sketch size that produced them. The second is a question of conditional probability. The claim that genomes in a given identity band “almost always” share a genus is a statement about P(distance | same genus). Anyone setting a cutoff needs P(same genus | distance), and the two are related through a base rate that, in type material, is heavily unfavorable. Whether that base rate is enough to bury the congeneric signal is an empirical question that does not appear to have been asked at this scale. The third problem is sampling. Genome collections are not uniform samples of the taxonomy: the number of congeneric pairs a genus contributes, grows with the square of the number of its sequenced species (a set of n taxa generates n(n−1)/2 unique pairwise comparisons, causing pair counts to increase quadratically with sample size), so a curve fitted on raw pairs is disproportionately the curve of a few large genera. A fourth problem is the reference collection itself. A threshold for a rank can only be calibrated against labels that the rank actually stands behind, and in a collection of complete genomes most names are inherited from *whatever the depositor believed or from a classifier’s prediction*. Type material is the one genome set in which every name is backed by ‘formal nomenclature’ and every genome is the nomenclatural anchor of its own species (Federhen, 2015; Arita et al.,2021), so a boundary fitted on it, is a boundary between named ranks rather than between prior assignments, despite the possibility of a small number of residual synonymies. That is why the measurement below is made on type material and nowhere else, and it is also what makes the residual error interpretable: when a call is wrong, one of the two names is a claim someone published.

This work measures P(same species | d) and P(same genus | d) over every pair of the prokaryotic type material, reports each in a pairwise and a nearest-neighbor view, weights by genus, and repeats the measurement against a second taxonomy and against two independent indices. The result is a pair of taxonomic boundaries together with the conditions under which they apply: the sketch sizes for which they were calibrated, the taxonomic ranks that bound them on either side, and the query conditions under which they cease to be valid. Measuring the entire type material collection, rather than a sample of it, also answers four additional questions that were not the focus of the exercise, but which stand alone. How far the general approximation d = 1 - ANI is from the measured equivalence, what single coefficient corrects it, and therefore where the 95 % species standard really falls? How far an alignment-based ANI axis reaches before it stops being defined, which turns out to be exactly where the genus question becomes hard?. Whether a sketch over proteomes is amino acid identity in more than name, and where the published ∼65 % genus criterion falls once it is measured rather than inherited?. And what happens when the query is an incomplete metagenome bin rather than a complete genome and the cutoff is fixed?.

## 2. Materials and Methods

### 2.1. Genome set and gold standard

The genome set was the NCBI type-material collection (Sayers et al., 2024): 30,209 assemblies downloaded with `datasets` (`--from-type --assembly-version latest --assembly-source genbank --exclude-atypical --mag exclude`), 29,195 bacterial and 1,014 archaeal. Type material was chosen because it is the widest-coverage genome set whose names are backed by formal nomenclature, and because each genome inherits its genus from that nomenclature rather than from a prediction. We resolved ranks with TaxonKit v0.20.0 (Shen and Ren, 2021) against a pinned NCBI taxonomy dump (downloaded 2026-07-10). Ranks are taken from the taxid lineage, never by parsing the binomial: splitting a name on its first token fails on 89 `Candidatus` names and on ∼57 bracketed names such as `[Clostridium] scindens`, which are precisely the taxonomically contested cases that dominate the tail of the distribution. All 23,359 distinct taxids resolved a full standard-rank lineage, with no genus missing and no disagreement between the species name in the lineage and the one parsed by NCBI.

Disqualifying conditions were assemblies sharing a below-species taxid (2,158; the same strain sequenced more than once, up to twelve times), assemblies whose NCBI ANI-based taxonomy check did not return OK (609), assemblies with CheckM completeness < 90 % or contamination > 5 % (8,440) (Parks et al., 2015), and two conditions that turned out to be empty in this collection - no genus in the lineage, and disagreement between the lineage and the NCBI species name. 21,345 assemblies (70.7 %) carry none of them and form the *gold* stratum used in sensitivity analyses. The per-assembly label table, with every flag kept as its own column, is Table S8. Assemblies sharing a species-level taxid are *not* flagged: 9,673 of them are distinct strains of the same species and constitute legitimate conspecific pairs.

### 2.2. Sketching and the all-versus-all comparison

Pre-existing sketches of the same collection contained 30,213 entries for 30,209 genomes: in two assembly directories the download had left `*_cds_from_genomic.fna` and `*_rna_from_genomic.fna` alongside the genome, and a sketch built by walking the file tree had taken those extracts as if they were independent genomes. All sketching here starts from a canonical manifest that selects `*_genomic.fna`, excludes those two suffixes, and verifies one entry per accession.

Three sketch sizes -s = 1,000, s = 10,000 and s = 100,000- were built from the same manifest with k = 21 and seed 42, so that sketch size is the only difference between them. The all-versus-all comparison uses `mash triangle -E -d <cutoff>`, which walks the lower triangle once and filters the edge list at the source; the stream is piped directly into a single-pass accumulator, so no intermediate file holds the raw comparison. Pairs above the cutoff are not lost: an exact pair census computed from group sizes gives the number of pairs in every taxonomic class, so what was not reported is recovered by subtraction. The common window is d ≤ 0.28, just below the measurable ceiling of s = 1,000; the larger sketches were also run at d ≤ 0.40. The three runs took about 5 min, 1 h and 10 h with 16 threads and produced 11.7 M, 100.8 M and 125.6 M edges below their cutoffs.

### 2.3. Pairwise and leave-one-out evaluation frameworks

We report every curve in two views because they answer different questions and, as shown below, do not behave the same way. The **leave-one-out view** takes, for each genome, its nearest neighbour among the others and asks whether that neighbour is congeneric; it evaluates the order statistic actually used in classification, the minimum distance to the reference set. Three nested scenarios were computed, each removing more of the query’s own taxonomy from the database: `as_reported` (whatever the nearest neighbour is), `no_self_strain` (replicate assemblies of the query’s own strain removed), and `novel_species` (every genome of the query’s own species removed, so the best possible hit is a different species). The genus results use `novel_species`, which is the out-of-domain condition a genus cutoff exists to serve; the species results use `no_self_strain`. The **pairwise view** gives P(class | d) over all reported pairs; it characterises the metric in general and carries the base rate.

### 2.4. Genus weighting

Because the pairwise contribution of a genus grows quadratically with its number of sequenced species, every aggregate is reported both unweighted (micro) and weighted (macro): the quantity is computed inside each genus, and the genera are then averaged with equal weight. Genera enter the macro average only above a declared minimum (5 calls in the leave-one-out view, 20 pairs per band in the pairwise view), and the number retained is reported alongside every estimate. The interval on the macro mean is a percentile bootstrap of 2,000 resamples over genera; the spread across genera is given as quartiles, because per-genus precisions are bounded and strongly skewed.

### 2.5. A second taxonomy

The same distances were relabelled using GTDB r232 (Parks et al., 2022), and the entire leave-one-out analysis was recomputed, changing only the labels. GTDB indexes genomes by RefSeq accession where one exists, so the paired accession from the NCBI assembly report resolves most lookups: 28,357 matches by RefSeq, 516 by GenBank, and 1,336 genomes absent, for 95.58 % coverage. Among matched genomes, GTDB disagrees with the NCBI genus name for 19.4 % and with the species name for 24.9 %. Because neither taxonomy is independent of genomic similarity, the two are used to bracket the answer rather than to choose between them (section 3.3).

### 2.6. An independent alignment-based axis

We computed alignment-based ANI for the same collection with skani (Shaw and Yu, 2023) (triangle -s 80 --min-af 5), yielding 682,384 pairs with ANI values. skani screens candidates with its own k-mer filter before aligning, so neither metric decides what the other sees, and no Mash-based prefilter is involved. We set the alignment-fraction floor below the tool’s default so distant congeners are retained, then apply the floor as an analysis decision; we measure its effect rather than assume it. The correction to the conversion d = 1 − ANI reported in section 3.4 is a least-squares fit through the origin of 1 − ANI on d, over the median ANI of each 0.005-wide distance band. The line is forced through the origin because identity is 100 % at distance zero by construction. Bands where the ANI axis resolves less than half of what Mash reports are excluded: past that point, the median describes the pairs skani still aligns rather than the pairs that exist. The fit is reported over 0 < d ≤ 0.13, the range the two boundaries occupy, and it is refitted independently at each sketch size.

### 2.7. A protein axis and its validation

The index with which taxonomy actually delimits the genus is amino acid identity, so a third axis was built over proteomes. GenBank assemblies carry no annotation, but 29,990 of the 30,209 (99.28%) have a paired RefSeq accession and therefore a PGAP protein set; we fetched these with the `datasets` client. Each proteome is stored under the **GenBank accession of its genome**, which lets every downstream step run on this axis unchanged. The 219 assemblies with no RefSeq counterpart have no proteome and are a declared gap. Sketching used k = 7 rather than the conventional protein k = 9, chosen on the measurement reported in section 3.3, with the same seed and sketch size as the DNA axis; the screening cutoff is 0.50, set from a pilot so that it clears the congeneric range with margin while keeping the edge count in the same order as the DNA axis.

The proxy was validated against the classical AAI: reciprocal best hits computed with diamond (Buchfink et al., 2021) at identity ≥ 30 % and coverage ≥ 70 % of the shorter sequence, over a subset of 60 genomes drawn from multi-species genera plus unrelated genomes, with all proteomes searched in a single database so that one alignment serves every pair. The genus has a second genome-based criterion, the percentage of conserved proteins (Qin et al., 2014), and it was measured on the same proteomes with its definition unchanged: a protein counts as conserved when it matches one in the other genome at E < 1e-5, above 40 % identity and over more than 50 % of its own length, and POCP is the summed conserved proteins of the two genomes over their summed protein counts. The alignment is diamond in ultra-sensitive mode rather than BLASTP, which the reference implementation of POCP reports as equivalent to within ∼0.16 percentage points (Hölzer, 2024). We used two subsets. The first is the AAI subset above, so that every pair carries both criteria; it spans the range over which the criteria stop being satisfied but holds only four pairs inside the proposed genus window. The second samples congeneric pairs from the all-versus-all stratified by distance band, one pair per genus per band so that the largest genera could not fill it, giving 80 genomes from 28 genera and populating the window itself. Distances for both subsets were recomputed from the same sketch parameters without a screening cutoff, and pairs sharing no hash are reported as having no distance rather than as distance 1.

### 2.8. Simulated metagenome bins, and containment

Every measurement above takes a complete genome as the query. To ask what a metagenome bin sees, bins were simulated from the type material itself rather than taken from a real assembly: a simulated bin carries its source accession, so the correct answer is known exactly. Each genome is cut into 25 kb contigs and contigs are dropped at random until the retained fraction reaches a target completeness. Dropping contigs at random is the optimistic case, and the results are therefore a lower bound on the degradation: a real binner loses repeats, mobile elements and strain-variable regions, which is exactly the material that carries the k-mers a sketch would otherwise share with a relative.

Four hundred query genomes were drawn one or two per genus, from genera holding more than one species; under `novel_species` a monospecific genus cannot be called correctly before any degradation is applied. Seven completeness levels give 2,800 clean bins, and completeness 1.0 is one of the levels, so each query is its own control. Containment, C = |B ∩ R| / |B|, depends only on how much of what a bin holds the reference explains, and is therefore the quantity a bin should be queried with. It follows from what `mash dist` reports as C = J(|B| + |R|) / ((1 + J)|B|), with J the Jaccard index behind the reported distance and the sizes taken from assembly length and from the bases the generator recorded. The containment threshold quoted against a distance cutoff is the fraction of k-mers two equal-sized genomes at that distance share, 2J/(1+J), which is 0.0652 for a cutoff of 0.13.

### 2.9. Reproducibility

The analysis is a pipeline of numbered scripts run in dependency order, each writing the tables the next one reads and the paper cites; the repository documents the exact invocation of every step. Every path is defined in a single configuration file. Each figure is generated from the result tables, never by recomputation, and figure generation is deterministic. Result tables, figures and the Supplementary Material (Tables S1–S15 and Figure S1) are deposited in full at https://doi.org/10.5281/zenodo.22185505, so every claim can be checked without rerunning anything. Tool versions are Mash v2.3, skani v0.1.4, diamond v2.2.4 and TaxonKit v0.20.0, against an NCBI taxonomy dump pinned at 2026-07-10 and GTDB r232.

## 3. Results and Discussion

### 3.1. The base rate and a Mash genus window that ends at 0.13

Over the 30,209 genomes of the prokaryotic type material there are 4.56 × 10^8^ pairs (*at the time of writing this study*). In bacteria, 1,777,246 are congeneric and 424,365,957 are inter-genus: 239 inter-genus pairs for every congeneric one. That ratio is the base rate any genus cutoff has to overcome; in archaea it is 66:1, which is by itself a reason not to pool the domains. The congeneric signal is also concentrated. Of 4,013 bacterial genera, 2,024 have at least two sequenced species, but the ten largest contribute **68.2 %** of the congeneric genome pairs and *Streptomyces* alone **36.2 %** (the full census by stratum and the ten leading genera are Table S13). A boundary fitted on raw pairs is, to a large extent, the boundary of *Streptomyces*.

A second constraint is set by the estimator as Mash converts an estimated Jaccard index *j* into a distance as d = −ln(2j/(1+j))/k (Ondov et al., 2016). The smallest non-zero *j* a sketch can express is 1/s, so with k = 21 the largest representable distance is 0.296 at s = 1,000, 0.406 at s = 10,000 and 0.515 at s = 100,000; beyond it a pair shares no hashes and is reported as distance 1. The genus threshold of 0.34 proposed by Zhu et al. (2019) is therefore **physically unobservable with a sketch of 1,000 hashes**; that work used s = 1,000,000, whose ceiling is 0.625, so the value is correct for its sketch and not transferable to a tool using a smaller one. Within the range that matters for the genus, the limitation of a small sketch is variance rather than range: at d ≈ 0.08 the standard deviation of d is ±0.0041 at s = 1,000, ±0.0013 at s = 10,000 and ±0.0004 at s = 100,000.

**For the genus window, the precision plateau ends at 0.13.** In the condition a classifier operates in -the nearest neighbour, with the query’s own species removed- precision of the genus call forms a **plateau of ∼96 % between cutoffs 0.07 and 0.13** and degrades only past 0.13 (**Figure 1a, b; Table 1**; every cutoff of every curve is in Table S4). Moving the cutoff from one end of that plateau to the other, 0.08 to 0.13, raises the number of genus calls by **86 % at no cost in precision**; pushing it on to 0.20 costs 4.2 points at s = 10,000 and 5.4 at s = 1,000.

**Figure 1.**
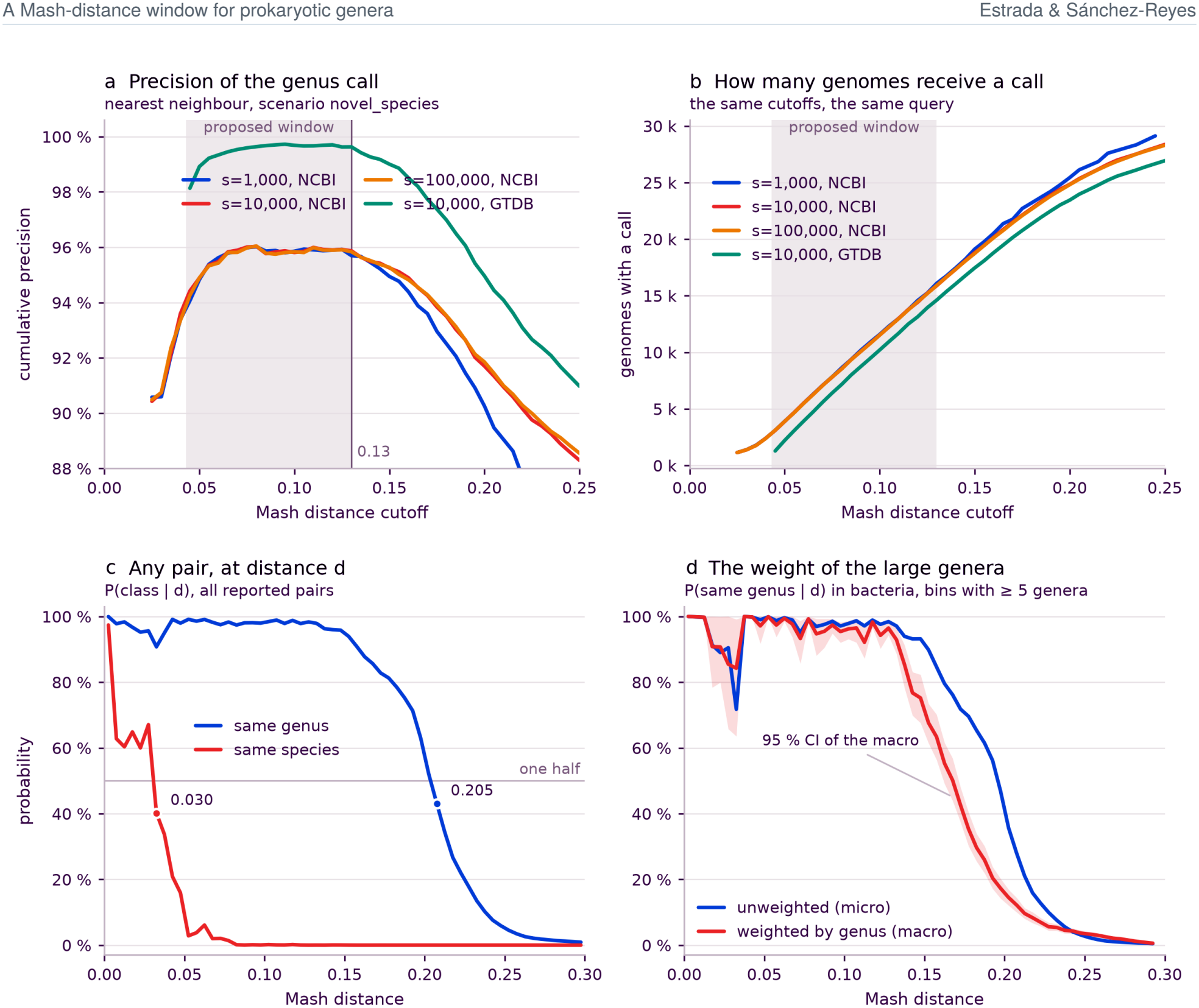
The genus window. (a) Cumulative precision of the genus call as a function of the distance cutoff, nearest neighbour under scenario `novel_species`, for the three sketch sizes under NCBI labels and for GTDB labels on the same distances. The s = 10,000 and s = 100,000 curves coincide; s = 1,000 separates from them only beyond 0.15. Each curve begins where a thousand calls stand behind it. (b) Number of genomes receiving a call at the same cutoffs. In (a) and (b) the shaded band is the proposed genus window. (c) The pairwise view: P(same species | d) and P(same genus | d) over all reported pairs of the s = 10,000 all-versus-all, in bins of 0.005; labelled points mark where each curve crosses one half. (d) P(same genus | d) for bacteria, unweighted (micro) and averaged over genera with equal weight (macro), with the 95 % percentile bootstrap interval of the macro estimate; bins with fewer than five qualifying genera are omitted.

**Table 1.** The genus window in the leave-one-out view. Scenario `novel_species`, all prokaryotes. The proposed cutoff is in bold. The last two columns give for the same number of calls, the alignment-based ANI cutoff that matches it and the precision it achieves (alignment-fraction floor 15 %); a dash marks either a coverage the ANI axis cannot reach or a row added for the shape of the curve.

| Cutoff | Calls, s = 1,000 | Precision | Calls, s = 10,000 | Precision | Calls, GTDB | Precision | Matched ANI cutoff | Precision |
|---|---|---|---|---|---|---|---|---|
| 0.05 | 3,907 | 94.83 % | 3,893 | 94.89 % | 2,218 | 98.92 % | ≥ 94.5 % | 94.30 % |
| 0.07 | 7,096 | 95.87 % | 7,087 | 95.89 % | 5,602 | 99.54 % | ≥ 92.0 % | 95.54 % |
| 0.08 | 8,638 | 96.02 % | 8,544 | 96.03 % | 7,170 | 99.64 % | ≥ 91.0 % | 95.50 % |
| 0.10 | 11,586 | 95.86 % | 11,530 | 95.81 % | 10,212 | 99.69 % | ≥ 89.0 % | 95.54 % |
| 0.11 | 12,999 | 95.91 % | 13,007 | 95.99 % | 11,697 | 99.67 % | - | - |
| 0.12 | 14,590 | 95.89 % | 14,427 | 95.90 % | 13,146 | 99.70 % | ≥ 86.5 % | 95.78 % |
| **0.13 (genus)** | **16,104** | **95.70 %** | **15,891** | **95.87 %** | **14,620** | **99.63 %** | ≥ 85.5 % | 95.71 % |
| 0.14 | 17,470 | 95.45 % | 17,343 | 95.49 % | 16,057 | 99.27 % | - | - |
| 0.15 | 19,123 | 94.94 % | 18,803 | 95.25 % | 17,464 | 99.00 % | ≥ 81.5 % | 95.62 % |
| 0.20 | 25,445 | 90.26 % | 24,845 | 91.70 % | 23,453 | 94.96 % | - | - |
| 0.25 | 29,129 | 84.81 % | 28,370 | 88.29 % | 26,933 | 90.97 % | - | - |

The far edge of the plateau is what fixes the genus cutoff, so it was located on a 0.005 grid rather than read off a coarse one. Taken as the set of cutoffs within 0.2 points of the maximum of its own curve, the plateau runs from 0.065 to **0.130** under NCBI labels and from 0.070 to **0.130** under GTDB: two taxonomies that disagree about 19.4 % of genus names end it in the same place. What follows is a break rather than a slope, and it shows most clearly in the price of coverage. Each additional thousand genus calls costs 0.06 points of precision between 0.11 and 0.12 and 0.02 points between 0.12 and 0.13, and then 0.27 points between 0.13 and 0.14, an order of magnitude more, after which it stays at that level or above. **The genus cutoff is therefore placed at the far edge of the plateau, 0.13**, where coverage stops being free. A cutoff anywhere between 0.07 and 0.13 is supported by the same measurement; what the measurement excludes is 0.14 and beyond.

This bounds the literature claim that genomes between 80 % and 95 % identity almost always share a genus (Kim et al., 2014; Qin et al., 2014; Konstantinidis et al., 2017). In the marginal band 0.13–0.20 the congeneric fraction is **79.3 %**, and the band begins at a measured 85 % identity (section 3.4) rather than at the 87 % that 1 − d would imply. “Almost always” therefore holds to about 85 % measured identity and breaks below it, where one pair in five is already inter-genus. The genus-weighted macro curve agrees with the micro curve within one point at every cutoff, and the micro estimate always falls inside the bootstrap interval of the macro.

### 3.2. The pairwise view, and the invariance of the window

Despite a base rate of 239:1 against, P(same genus | d) over all pairs holds at ∼98 % up to distance 0.13 (Figure 1c; counts by band in Table S14 and in bins of 0.005 in Table S2). Of the 454 million inter-genus pairs, 1,812 fall below 0.13, 0.0004 %. The base rate is enormous and the separation is nonetheless clean, because the inter-genus distribution has almost no mass in the near zone. Read as a crossing, P(same genus | d) falls through one half across 0.205. However, weighting changes this view substantially (Figure 1d, Table S3). In the 0.15-0.20 band the genus-weighted macro estimate is 29.7 % against a micro estimate of 63.8 %, and in 0.13-0.15 it is 80.7 % against 93.5 %. An unweighted pairwise curve is largely the curve of the largest genera, exactly as the sampling argument predicts; the median genus is at 100 % up to 0.15 while the first quartile falls to 75.3 %, so the error is concentrated in a minority of genera. That imbalance does not propagate to the leave-one-out view of section 3.1, because there each genome votes once and the weight of a genus is linear in its number of species rather than quadratic. The two views therefore agree on where the genus boundary lies, 0.13, and disagree on how bad the region beyond it looks; the leave-one-out view is the one a classifier experiences.

The window is invariant to sketch size, domain and assembly quality. Repeating the analysis on the s = 10,000 and s = 100,000 all-versus-all runs reproduces the s = 1,000 result to within 0.2 points up to cutoff 0.13 (95.87 % and 95.83 % against 95.70 % at 0.13), with the same plateau (Figure 1a). Divergence appears only from 0.15, where the noise of s = 1,000, and then its ceiling of 0.296, begin to corrupt the estimate; multiplying the sketch by ten again buys at most 0.28 points anywhere on the curve, and at matched coverage the cutoffs of s = 10,000 and s = 100,000 are identical in all nine rows (Table S11). For a genus cutoff at 0.13 or below, a sketch of 1,000 hashes is sufficient; above 0.15, 10,000 hashes are enough, and the error remaining there is real overlap between genera rather than estimation noise.

Archaea place the boundary in the same position and hold it more cleanly: at cutoff 0.13 their precision is 98.8 % against 95.8 % for bacteria, and the 248 archaeal queries whose nearest usable neighbour falls below 0.08 get the genus right every time (Figure S1a, Table S15). The archaeal estimate rests on 578 calls, and the likeliest explanation is nomenclatural rather than biological, since archaeal taxonomy has undergone fewer recent genus splits. Assembly quality hardly matters: the CheckM gate, which removes 28 % of the collection, moves bacterial precision at 0.13 by half a point (95.76 % → 96.33 %; Figure S1b). None of the six strata changes the shape of the curve: a plateau to 0.13–0.15 and a fall afterwards.

### 3.3. NCBI against GTDB, three estimators, and the formal genus criteria

Under `novel_species`, an erroneous call below 0.05 means two genomes above 95 % identity, inside the operational species boundary, carrying different genus names. In that band there are 3,893 calls and 199 errors (5.11 %), and all 199 are conflicts of this kind. The most frequent pairs are *Escherichia*/*Shigella* (9 cases), *Kitasatospora*/*Streptomyces* (6), *Mycobacterium*/*Mycolicibacterium* (6) and *Macrococcoides*/*Macrococcus* (6), recent and in several cases contested genus splits. The most extreme pair sits at distance 0.000002: *Noviluteimonas caseinilytica* and *Lysobacter helvus*, the same genome under two genus names. The worst-performing genera tell the same story: *Mediterraneibacter* fails 15 of 19 queries, *Ruminococcus* 11 of 16 and *Bacillus* 39 of 198, all genera that recent revisions have dismembered.

Relabelling the same distances with GTDB converts that reading into a measurement (**Table 2**). At cutoff 0.13 the errors fall from 656 to 54, a 92 % reduction, and the plateau holds at 99.7 % from 0.07 and still 99.0 % at 0.15 (**Figure 1a**). **171 of the 199 conflicting queries (85.9 %) are reconciled in GTDB**, 24 cannot be judged because one genome is absent from GTDB, and only 4 remain separated. Aggregated by genus pair, **62 of 71 pairs are reconciled and none is actively kept apart** (Table S12, and Table S1 for the complete form). Reconciliation does not always mean adopting the older name: *Duganella*/*Pseudoduganella* resolves to a third genus, *Rugamonas*, and *Ectopseudomonas*/*Pseudomonas* to *Aquipseudomonas*. The four queries GTDB keeps apart are all *Escherichia coli* against *Shigella sonnei*, and GTDB assigns those *Shigella* genomes to an alphanumeric placeholder genus. One conflict is not nomenclatural at all: `GCA_056431065.1`, deposited as *Actinomadura yumaensis* (*Actinomycetota*), sits at distance 0.0223 from *Acinetobacter baumannii* (*Pseudomonadota*), with 50.6 % completeness, 10.8 % contamination and an inconclusive NCBI taxonomy check; it is a misidentified or contaminated deposit of type material.

**Table 2.** The same distances under two taxonomies. Leave-one-out view, s = 10,000, scenario `novel_species` for the genus and `no_self_strain` for the species (bacteria, s = 1,000). Conflicts are genus-name disagreements between genomes at d < 0.05 under NCBI labels.

| **Measure** | **NCBI taxonomy** | **GTDB r232** |
|---|---|---|
| Genomes labelled | 30,209 | 28,873 (95.58 %) |
| Genus / species names differing from NCBI | - | 19.4 % / 24.9 % |
| Genus plateau (cutoffs within 0.2 points of maximum) | 0.065–0.130 | 0.070–0.130 |
| Genus precision at d ≤ 0.13 (calls) | 95.87 % (15,891) | 99.63 % (14,620) |
| Genus errors at d ≤ 0.13 | 656 | 54 |
| Genus precision at d ≤ 0.15 | 95.25 % | 99.00 % |
| Species precision at d ≤ 0.043 | 90.1 % | 97.6 % |
| Conflicting queries at d < 0.05 | 199 | 171 reconciled, 4 kept apart, 24 not assessable |
| Conflicting genus pairs at d < 0.05 | 71 | 62 reconciled, 0 kept apart, 9 not assessable |

Since the minimal standards of 2018, new species descriptions are expected to report ANI or digital DDH against the closest type strains (Chun et al., 2018); NCBI checks submitted names by ANI against type-strain assemblies and treats roughly 96 % identity over 90 % coverage as confirmation (Ciufo et al., 2018); and GTDB delimits species by ANI and genera by relative evolutionary divergence on a concatenated-gene tree (Parks et al., 2022). The circularity is therefore real, but it is uneven across ranks. It is strongest at the species: a cutoff recovered near 95 % ANI partly remeasures the criterion by which many recent species were circumscribed, which is why the species boundary is presented here as a validation of the method rather than as an independent finding (section 3.4). It is weakest at the genus: no genus in the type material was delimited with Mash distance or nucleotide ANI. Genus descriptions rest on 16S rRNA gene and core-gene phylogenies, on phenotype and, where genomic, on AAI or POCP, so the position of the plateau’s edge at 0.13 is not written into the labels. Three measurements bound how much the residual circularity could matter. First, the two taxonomies bracket the answer: NCBI gives a lower bound (∼96 %), contaminated by obsolete nomenclature but not built from Mash; GTDB gives an upper bound (∼99.6 %), genomically coherent but defined partly by what it measures; both end the plateau at 0.130. Second, the most directly circular gate, NCBI’s own ANI check, moves bacterial genus precision at 0.13 by 0.7 points (95.76 % → 96.43 %; Table S15) and changes neither the shape nor the edge of the plateau. Third, the external test of section 3.5 uses labels assigned by other authors from BLASTN ANI and whole-genome phylogenies, on genomes that are not type material.

The genus is delimited taxonomically by amino acid identity, not by nucleotide identity, so the window was tested against two other estimators: alignment-based ANI and a Mash sketch over the RefSeq proteomes of the same genomes (section 2.7). The protein axis covers 29,990 of the 30,209 genomes (99.28 %), sketched at k = 7 and compared all against all in 13 minutes. The k of a sketch does not transfer between alphabets: with twenty amino acids the ceiling of section 3.1 becomes 0.888 at k = 7 and 0.691 at k = 9, and on a pilot of 100 proteomes the share of inter-genus pairs sharing no hash is 1.6 % at k = 7, 16 % at k = 9 and 39 % at k = 11. Because the three axes carry different scales, they are compared at equal coverage (**Figure 2a**, **Table 3**).

**Figure 2.**
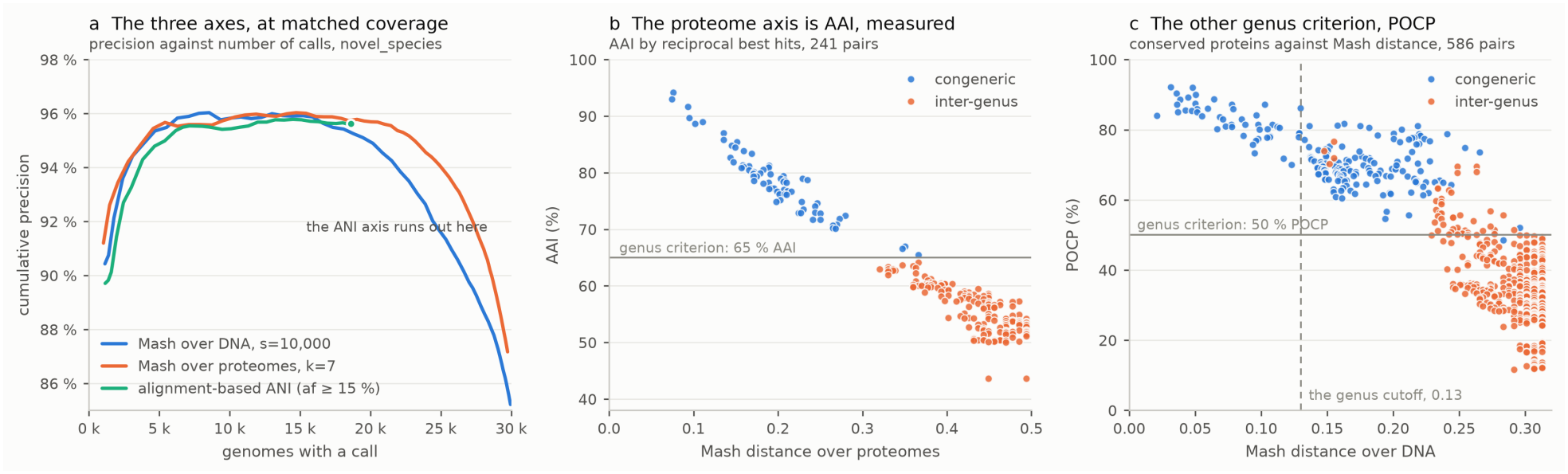
Three estimators, and the two formal genus criteria. (a) Precision against the number of genomes receiving a call for Mash over DNA, Mash over proteomes and alignment-based ANI; each curve starts where a thousand calls stand behind it and ends where its axis runs out. (b) Real AAI by reciprocal best hits against the protein sketch distance, over the 241 subset pairs inside the screening window, with the 65 % genus criterion marked. (c) Percentage of conserved proteins against Mash distance over DNA, for the 586 pairs of the two subsets below distance 0.32, with the 50 % genus criterion and the proposed genus cutoff marked.

**Table 3.**
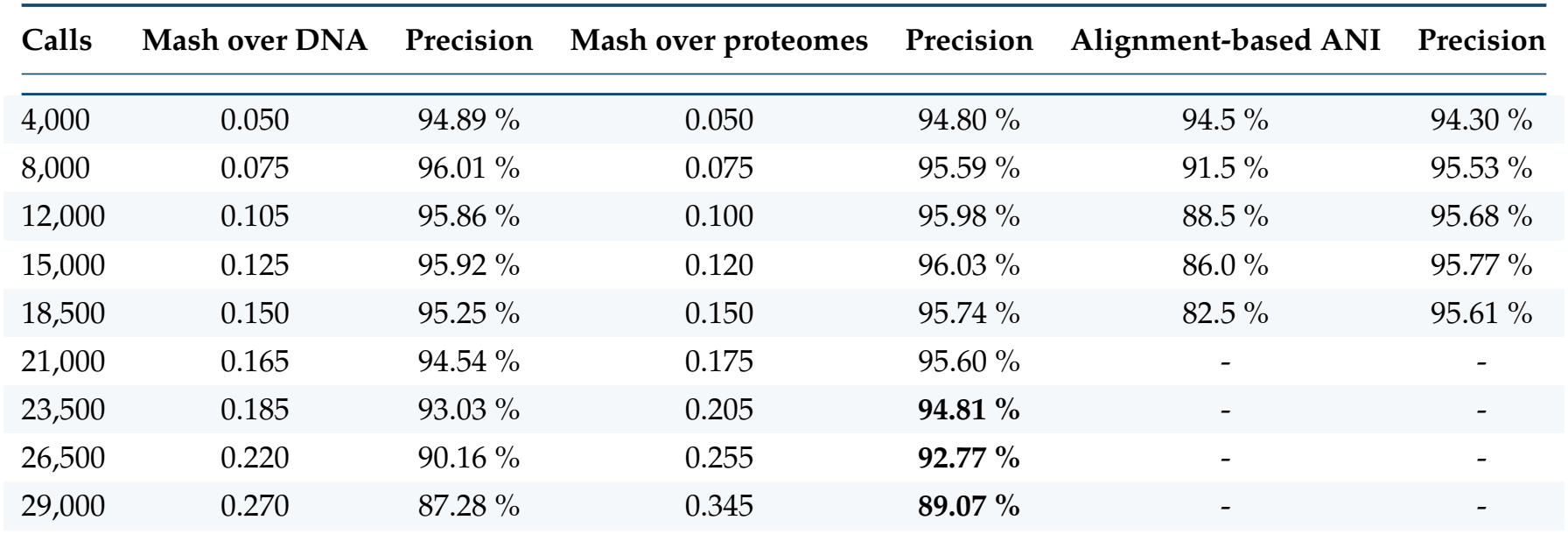
The three axes at matched call volume. Each cell is the cutoff on that axis whose call volume comes closest to the target, and the precision of the genus call there; volumes reached agree between axes to within 3.4 % in every row but the first. The ANI column uses an alignment-fraction floor of 15 %; its blank cells are the axis running out. Maximum reach: 29,949 calls at 85.22 % for DNA, 29,743 at 87.17 % for proteomes, 18,611 at 95.62 % for ANI.

| **Calls** | **Mash over DNA** | **Precision** | **Mash over proteomes** | **Precision** | **Alignment-based ANI** | **Precision** |
|---|---|---|---|---|---|---|
| 4,000 | 0.050 | 94.89 % | 0.050 | 94.80 % | 94.5 % | 94.30 % |
| 8,000 | 0.075 | 96.01 % | 0.075 | 95.59 % | 91.5 % | 95.53 % |
| 12,000 | 0.105 | 95.86 % | 0.100 | 95.98 % | 88.5 % | 95.68 % |
| 15,000 | 0.125 | 95.92 % | 0.120 | 96.03 % | 86.0 % | 95.77 % |
| 18,500 | 0.150 | 95.25 % | 0.150 | 95.74 % | 82.5 % | 95.61 % |
| 21,000 | 0.165 | 94.54 % | 0.175 | 95.60 % | - | - |
| 23,500 | 0.185 | 93.03 % | 0.205 | **94.81 %** | - | - |
| 26,500 | 0.220 | 90.16 % | 0.255 | **92.77 %** | - | - |
| 29,000 | 0.270 | 87.28 % | 0.345 | **89.07 %** | - | - |

Over the first five rows of Table 3 no two axes differ by more than 0.5 points: at matched call volume, alignment-based ANI reaches 95.71 % against 95.87 % for Mash at cutoff 0.13. Three estimators built on different alphabets and algorithms put the same ∼96 % ceiling at the same place, so the plateau is a property of the taxonomic rank, not of the MinHash estimator. Beyond it, the axes differ in reach. Alignment-based ANI is complete to d = 0.15 and then collapses, to 47.5 % of the pairs in 0.15–0.20 and 0.23 % in 0.20–0.25 (Figure 3b): the axis stops being defined exactly where the genus question becomes hard. The protein axis keeps measuring, holding 1.8 points over the DNA axis at 23,500 calls and 2.6 at 26,500, and the advantage grows under genus weighting (macro 93.02 % against micro 88.86 % at cutoff 0.35). Repeating the conflict catalogue above on the protein axis returns 188 conflicting queries over 68 genus pairs, of which GTDB reconciles 86.7 % and 86.8 %, against 85.9 % and 87.3 % on the DNA axis, with the same leading pairs. At matched coverage, k = 7 and k = 9 differ by no more than 0.17 points in any row.

**Figure 3.**
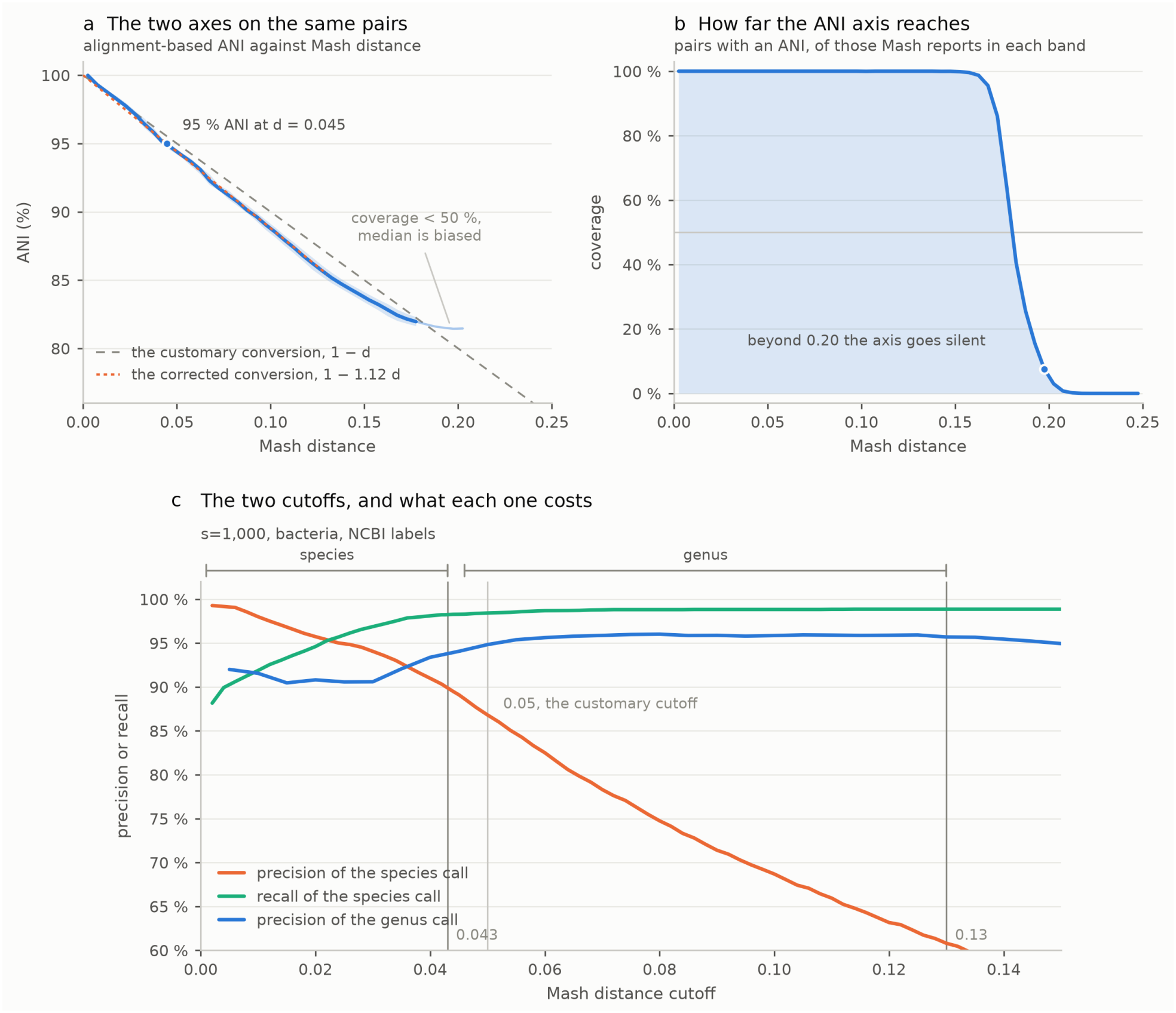
The species boundary as validation. (a) Median alignment-based ANI against Mash distance, with the interquartile range, against the customary conversion 1 − d and the corrected 1 − 1.12 d drawn over the range it was fitted on; the measured line is faint where the ANI axis resolves a minority of the band. (b) Fraction of the pairs Mash reports in each band for which skani returns an ANI. (c) Precision and recall of the species call and precision of the genus call as a function of the distance cutoff, at s = 1,000 under NCBI labels. The brackets mark the two proposed windows; the thin rule marks the customary species cutoff of 0.05.

Against the classical AAI by reciprocal best hits (60 genomes, 246,980 proteins, 1,770 pairs), congeneric and inter-genus pairs separate without overlap: the most distant of 72 congeneric pairs sits at 65.5 % AAI (median 78.6 %) and the closest of 1,698 inter-genus pairs at 64.1 % (median 43.6 %), so the ∼65 % genus criterion (Konstantinidis and Tiedje, 2005; Barco et al., 2020) is the exact point at which these data divide. Over the 241 pairs inside the screening window the protein sketch distance tracks AAI at **r = −0.977** (Figure 2b, Table S6). POCP separates the classes less cleanly, with five of 1,770 pairs on the wrong side of the 50 % criterion, all of them borderline pairs in the *Bacillaceae* and *Rhodobacteraceae* already catalogued above and all resolved correctly by AAI. Placed on the Mash DNA axis, the two formal criteria fall together: the 65 % AAI criterion runs out between d = 0.244 and 0.301, and 50 % POCP between d = 0.266 and 0.329. On the second subset, which populates the window itself (80 genomes, 28 genera), the lowest POCP among the 44 congeneric pairs below d = 0.13 is **70.0 %** (median 83.3 %), twenty points above the criterion (Figure 2c, Table S9). We observed that the window never admits a pair that the formal genus definition would reject, and the region between 0.13 and ∼0.28, where genomes still satisfy the formal criteria but the nearest neighbour stops carrying the right genus name, is the grey zone of Box 1 rather than part of the window.

However, the validation subsets are deliberately enriched in multi-species genera, because a random sample would be inter-genus 239 times out of 240; they establish the shape of the relation. Only 241 of the 1,770 pairs of the first subset fall inside the screening window. POCP is a count of detected homologues and depends on the sensitivity of the aligner. The 219 assemblies with no RefSeq counterpart are absent from every protein-axis curve.

### 3.4. Validation at the species rank, and the decision rule

#### Interestingly, on validation at the species rank we observed the 95 % ANI standard sits well at 0.043, not 0.05 in the Mash space

The same measurement may recover the species boundary, and in doing so tests the method against the one threshold that does have an external anchor. Read on the same pairs, alignment-based ANI and Mash distance disagree systematically about identity (**Figure 3a**, Table S5). The measured value sits below the identity that 1 − d implies, and the gap widens with distance: at d = 0.05 the median ANI is 94.15 % rather than 95 %, at d = 0.08 it is 90.72% rather than 92 %, and at d = 0.13 it is 85.17 % rather than 87 %. Inverted, **the pairs skani calls 95.0–95.5 % identical sit at a median Mash distance of 0.0424** (Q1–Q3 0.0408–0.0447), and 0.0426 at s = 1,000. The direction is not explained by how skani measures, since ANI over the alignable portion would push the value up. The excess grows with distance, so the correction is a slope; fitted through the origin over 0 < d ≤ 0.13, that is:

**ANI = 1 − 1.12 d**, equivalently **d = 0.89 (1 − ANI)**, for 0 < d ≤ 0.13.

The coefficient is 1.1231 at *s* = 10,000 and 1.1359 at *s* = 1,000, and the rounded form reproduces every band median at either sketch size to within 0.32 points. **1 − d overstates identity by 12 d points**: 0.6 points at the customary 0.05, which is the whole distance between claiming 95 % and delivering it.

The corrected conversion puts 95 % ANI at d = 0.0446. Although Ondov et al. (2016) established an initial and useful Mash/ANI equivalence in their evaluation of a set of RefSeq genomes, our results, which are weighted using type material, update this equivalence. This may impact the accuracy of inferences made using large datasets based solely on Mash, which is the standard for speed and accuracy.

The leave-one-out species call agrees (**Figure 3c**; scenario `no_self_strain`, bacteria, s = 1,000; no figure moves by more than 0.3 points at s = 10,000). Raising the cutoff from 0.0426 to 0.05 increases recall by **0.2 points** (98.23 % → 98.43 %) and costs **3.3 points of precision** under NCBI labels (90.07 % → 86.81 %) and 3.7 under GTDB. Of the 1,891 erroneous calls at 0.05, 1,760 (93.1 %) are congeneric, right genus and wrong species, and most of that error dissolves under GTDB (99.8 % at 0.03). **We therefore place the species cutoff at d ≤ 0.043**, the conservative end of the interval between the measured median and the corrected conversion; it corresponds to 95.2 % identity.

For a whole-genome query classified against the type material, our measurements give: **genus at 0.043 < d ≤ 0.13** (∼85–95 % measured ANI; precision 95.9 % under NCBI and 99.6 % under GTDB, all prokaryotes), **species at d ≤ 0.043** (≥ 95 % ANI; 90.1 % and 97.6 %, bacteria), and abstention beyond 0.13. They hold at any sketch size from 1,000 hashes upward (section 3.2), are bracketed by the choice of taxonomy (section 3.3), are reproduced by alignment-based ANI and by a protein sketch (section 3.3), and are stated for a complete genome; section 3.5 gives the query condition under which the genus window survives and the species cutoff does not. Box 1 restates them as an operational rule, with the two grey zones in which a Mash call should be carefully analyzed.

##### Box 1. A decision rule for Mash-based placement against prokaryotic type material

*Applies to* a complete or near-complete genome queried against type-strain genomes with Mash (k = 21, s ≥ 1,000; s = 10,000 recommended). *d* is the distance to the nearest type genome. Report s and k with every call, and convert d to identity as ANI ≈ 1 − 1.12 d, not 1 − d.

- **d ≤ 0.040 — species.** Assign the species of the nearest type strain (≥ 95.5 % ANI by the corrected conversion).
- **0.040 < d ≤ 0.050 — species grey zone.** Measured identity runs from ∼95.5 % to ∼94.4 %. Accept the species call up to 0.043, but confirm it with alignment-based ANI against the type strain, reporting the aligned fraction (skani, FastANI), or with digital DDH (TYGS); never treat 0.05 as 95 %.
- **0.043 < d ≤ 0.13 — genus.** Assign the genus of the nearest type strain; the species is undescribed or absent from the reference. Expected precision 95.9 % (NCBI) to 99.6 % (GTDB). If the two genomes carry different genus names below d = 0.05, suspect a nomenclatural conflict and check GTDB.
- **0.13 < d ≤ 0.28 — genus grey zone.** No automatic call: the nearest neighbour is congeneric only ∼79 % of the time in 0.13–0.20, yet the formal criteria are still met up to d ≈ 0.24–0.33. Compute AAI (≥ 65 %) and POCP (≥ 50 %) against type genomes of every candidate genus, and place the genome phylogenomically (GTDB-Tk or a core-gene tree). A protein sketch (k = 7) still keeps 93–95 % precision at the coverage this zone adds (Table 3) and is a cheap prescreen.
- **d > 0.28 — outside any type genus.** Candidate novel genus or higher taxon; decide by phylogenomics and AAI/POCP. At s = 1,000 the sketch ceiling is 0.296, so a reported distance of 1 means “unmeasured”, not “unrelated”.

*Incomplete queries (metagenome bins).* Below ∼25 % completeness the species rule cannot be applied, because incompleteness alone moves a bin beyond 0.043 from its own genome. Query bins by containment; a containment of 0.0652 corresponds to the genus cutoff of 0.13. Audit how many bins receive a call, not only the precision of the calls.

### 3.5. Two tests outside the calibration: *Fusobacterium* and metagenome bins

#### *Fusobacterium*: an independent test case

The cutoffs were derived over type material across all prokaryotes. Whether they survive contact with a genus whose taxonomy is actively disputed can be asked without circularity thanks to a recent revision. Bi et al. (2026) recomputed the taxonomy of *Fusobacterium* -a genus containing pathogens of the oral cavity, of invasive infection and of colorectal cancer- from BLASTN-based ANI over 540 RefSeq genomes and whole-genome phylogenies, arriving at 34 species and at a genus-specific species boundary of 93.4–93.9 % ANI, well below the conventional 95 %. Their revised assignments are published per genome, which makes them usable as an external gold standard.

Measured on the same genomes, the discontinuity they describe is present on the Mash axis at **d = 0.049-0.054**: the most distant intra-species pair sits at 0.0492 and the closest inter-species pair at 0.0536. That gap is wider than the species cutoff proposed here, yet the cutoff is unaffected by it. Classifying each of the 533 retrievable genomes against **type strains alone**, with the 0.043 cutoff and no adjustment, returns a call for 481; of these, 476 (**98.96 %**) agree with the revised species and 300 (62.37 %) with the original NCBI name (per-genome calls in Table S10). Among the 177 genomes whose NCBI name and revised name differ, the cutoff returns the revised name **176 times and the superseded name not once**, recovering the reassignments that carry the clinical weight: 29 genomes from *F. nucleatum* to *F. watanabei*, six to *F. animalis* and five to *F. vincentii*. The 52 genomes without a call are not failures: 15 are the only representative of their species in the set, and the rest belong to species with no type strain deposited.

The single systematic disagreement is chronological: five genomes assigned to *F. nucleatum* sit closer to the type strain of *F. abscessus* (d ≈ 0.019) than to that of *F. nucleatum* (d ≈ 0.042). That type strain entered RefSeq on 5 March 2026, five days before the revision was published; the two type strains lie at d = 0.0416 from each other, inside the species cutoff, so by the criterion of this paper they are conspecific. The genus window is equally undisturbed: the eight outgroup genomes placed outside *Fusobacterium*, including *Zandiella naviformis*, all sit between d = 0.247 and 0.320, at more than twice the 0.13 boundary. Their analysis rests on a 145,530-pair BLASTN ANI matrix; the classification reported here is a Mash sketch and a nearest neighbour, and runs in seconds.

However, their revised assignments rest partly on phylogenetic evidence this work does not reproduce, so the agreement measured is with their conclusions and not an independent confirmation of the species concepts. Seven of their 540 genomes have since been suppressed from RefSeq and could not be retrieved; none of them defines the edge of the gap.

On other side, a metagenome bin holding the fraction *c* of its genome’s k-mers has, against that genome, a Jaccard index of exactly *c*; its distance to itself is therefore fixed by completeness alone: 0.019 at 50 %, 0.037 at 30 %, 0.052 at 20 %. Measured across the grid, the derivation holds to within 0.0013. **The degradation is strongly asymmetric between the two boundaries**: the species cutoff of 0.043 is consumed by incompleteness alone at **25.4 %** completeness, whereas the genus cutoff of 0.13 survives to **3.4 %**.

As completeness falls from 100 % to 10 %, the precision of the 0.13 cutoff drops by 7 points, from 92.36 % to 85.37 %, but the number of bins it answers for collapses from 157 to 41, a loss of 74 % of the calls (**Table 4**, **Figure 4**; full grid in Table S7). The nearest neighbour by distance loses only 8 points while the query loses 90 % of its genome. The containment threshold of section 2.8 holds both quantities flat, 160 to 172 calls at 91.3-92.6 % precision down to 10 % completeness. Containment is therefore the right index for an incomplete query, which is the design already adopted by tools built for that case.

**Figure 4.**
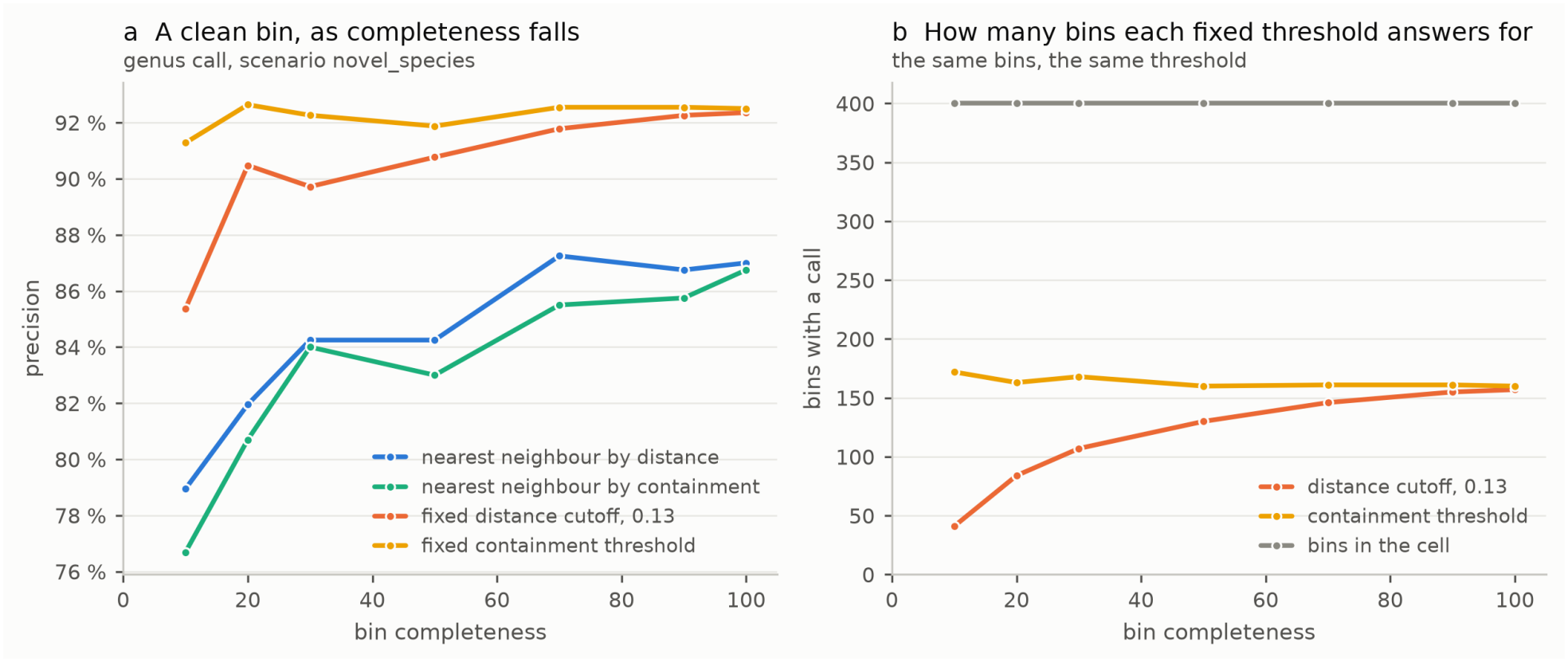
What a metagenome bin sees. (a) Precision of the genus call against bin completeness, scenario `novel_species`, under four decision rules: nearest neighbour by distance, nearest neighbour by containment, a fixed distance cutoff of 0.13 and the matching containment threshold. (b) The number of bins each fixed threshold still answers for, against the 400 in each cell.

**Table 4.** The genus calls on simulated bins, by completeness with 400 bins per row. Precision is of the genus call; the two cutoff columns also report how many of the 400 bins receive a call. The absolute precision is not comparable to Table 1, because the queries are a genus-uniform sample drawn only from multi-species genera; what is comparable is each row against the intact genome in the first.

| **Completeness** | **Nearest by distance** | **Nearest by containment** | **Cutoff 0.13: calls** | **precision** | **Containment threshold: calls** | **precision** |
|---|---|---|---|---|---|---|
| 100 % | 87.00 % | 86.75 % | 157 | 92.36 % | 160 | 92.50 % |
| 90 % | 86.75 % | 85.75 % | 155 | 92.26 % | 161 | 92.55 % |
| 70 % | 87.25 % | 85.50 % | 146 | 91.78 % | 161 | 92.55 % |
| 50 % | 84.25 % | 83.00 % | 130 | 90.77 % | 160 | 91.88 % |
| 30 % | 84.25 % | 84.00 % | 107 | 89.72 % | 168 | 92.26 % |
| 20 % | 81.95 % | 80.70 % | 84 | 90.48 % | 163 | 92.64 % |
| 10 % | 78.95 % | 76.69 % | **41** | 85.37 % | **172** | 91.28 % |

### 3.6. Where the window sits among existing tools?

The window is not a replacement for the tools taxonomists already use; it is the step that tells them where to look and how much to trust a fast answer. **TYGS** (Meier-Kolthoff and Göker, 2019) is the reference service for species description: it computes digital DDH against type-strain genomes and delimits species and subspecies. It answers the species question with greater authority than any sketch, but it is not built to assign a genus to a genome with no conspecific type strain, which is exactly the `novel_species` condition the window was calibrated in. The two are complementary: a Mash distance below 0.043 identifies the type strain against which a dDDH confirmation is worth running, and a distance in the genus window assigns the genus with a stated precision when no conspecific type strain exists. **GTDB-Tk** (Chaumeil et al., 2020; Chaumeil et al., 2022) places genomes in the GTDB reference tree and assigns ranks by relative evolutionary divergence and ANI to species representatives. Its answer is phylogenetically coherent but is given in GTDB names, which for 19.4 % of the matched type genomes differ from the validly published genus. The window gives a nomenclatural, type-anchored answer at negligible cost, and Table 2 shows how far the two answers can be expected to diverge; in the grey zone between 0.13 and 0.28, phylogenomic placement of the kind GTDB-Tk provides is the appropriate arbiter. **Fast ANI tools** such as FastANI (Jain et al., 2018) and skani (Shaw and Yu, 2023) are as precise as the sketch at matched coverage (Table 3), but stop answering beyond ∼80 % identity: 4,372 type genomes have no ANI neighbour at all, and 11,598 `novel_species` queries receive no ANI call at the 15 % alignment-fraction floor, their nearest Mash neighbour sitting at a median d = 0.217. They cannot arbitrate the region where genus assignments are disputed, because they do not reach it.

The result also bears on the debate on prokaryotic species definitions carried in this journal. Rosselló-Móra and Amann (2015) argued that species circumscription should become genome-based and operational, and Rosselló-Móra and Whitman (2019) set out how nomenclature and classification should respond to genome-scale and uncultivated diversity. The measurements here add a practical requirement to both positions: an operational threshold is only meaningful together with the estimator, the sketch size and the reference taxonomy it was calibrated against, and an honest statement of where it must abstain.

## Conclusions

Three numbers come out of this measurement and they are meant to be used: **genus at 0.043 < d ≤ 0.13, species at d ≤ 0.043, abstention beyond 0.13.** The genus window is the primary result with a ∼96 % plateau between 0.07 and 0.13 under NCBI labels and ∼99.6 % under GTDB, invariant to a hundredfold increase in sketch size, to genus weighting, to domain, to assembly quality, and to replacing the index with alignment-based ANI or a protein sketch. 92 % of the errors at 0.13 disappear when the labels change, and every error below 0.05 is a taxonomic conflict. It sits well inside both formal genus criteria, so it never admits a pair the formal definition would reject. The species boundary, recovered from the same data, validates the method and corrects a standing conversion.

Four things follow that any pipeline reporting Mash distances can apply today.

1. **Report the sketch size next to any threshold, and check the threshold against the ceiling before adopting it.** The largest distance a sketch can express is −ln(2/(s+1))/k: 0.296 at s = 1,000.
2. **Stop deriving identity as 1 − d; use ANI = 1 − 1.12 d.** The 95 % species standard sits at d = 0.043, not 0.05; a pipeline cutting at 0.05 admits pairs at ∼94 % while reporting them as 95 %.
3. **Ten thousand hashes is enough.** s = 10,000 and s = 100,000 give identical cutoffs at every coverage measured; below 0.13 a thousand hashes already suffice.
4. **Treat 0.13–0.28 as a grey zone, and audit call volume.** Beyond the window, arbitrate by AAI, POCP or phylogenomics (Box 1); for bins, query by containment and report how many queries receive a call, because a fixed distance cutoff fails by falling silent.

## Supplementary data

Supplementary Tables S1–S15 and Figure S1 are available at https://doi.org/10.5281/zenodo.22185505.

## Acknowledgements

We thank the Unidad Universitaria de Secuenciación Masiva y Bioinformática (UUSMB-UNAM) for providing infrastructure support.

## Data Availability

Every dataset the study relies on is public. The genome assemblies are the NCBI type-material collection, retrieved with the `datasets` client under the accessions listed in `data/genome_manifest.tsv`; the taxonomy is an NCBI dump pinned at 2026-07-10 and GTDB r232. The gold-standard label table, the pair census, every result table underlying the figures and tables, and the Supplementary Material are in the repository at https://github.com/BioTools-Dev/mash_boundaries and archived at https://doi.org/10.5281/zenodo.22185505, under CC-BY-4.0. The intermediate products that are large and regenerable -sketches, the raw pairwise distances and the DIAMOND working directory- are not deposited; each is rebuilt by the numbered script that produced it. For the test case of section 3.5 the revised species assignments and the accessions of the 533 genomes are deposited as `data/fusobacterium_bi2026_labels.tsv` and `data/fusobacterium_accessions.txt`, derived from the open-access supplementary data of Bi et al. (2026).

- **Project name:** mash_boundaries
- **Project home page:** https://github.com/BioTools-Dev/mash_boundaries
- **Archived version:** https://doi.org/10.5281/zenodo.22185505
- **Operating system:** GNU/Linux
- **Programming languages:** Python 3, Bash
- **Dependencies:** Mash v2.3 (Ondov et al., 2016); skani v0.1.4 (Shaw and Yu, 2023); diamond v2.2.4 (Buchfink et al., 2021); TaxonKit v0.20.0 (Shen and Ren, 2021); NCBI `datasets`; zstd v1.5.7; Python 3.14 with matplotlib for the figures.
- **Hardware:** the full analysis runs on a single machine; on 16 threads the all-versus-all takes 6 minutes at s = 1,000, 1 hour at s = 10,000 and 11 hours at s = 100,000, alignment-based ANI 52 minutes and the bin sweep 1 hour. **Every conclusion of the paper is reachable at s = 10,000.**
- **License:** MIT for the code; CC-BY-4.0 for the label table and the result tables.
- Restrictions to use by non-academics: none.

## Author contributions

Karel Estrada: conceptualization, methodology, software, formal analysis, visualization, writing-original draft. Ayixon Sánchez-Reyes: conceptualization, methodology, investigation, formal analysis, supervision, writing - original draft. Both authors read and approved the final manuscript.

## Ethics approval

Not applicable. The study analyses publicly available genome assemblies and involves no human or animal subjects.

