## Supplementary_S13-S15_FigS1. for "A calibrated Mash-distance window for prokaryotic genus delimitation across all type material"

These items continue the numbering of Tables S1–S12 and are deposited with them at <https://doi.org/10.5281/zenodo.22185505>.

**Table S13. Pair census and the concentration of the congeneric signal.** (a) Pairs by class and stratum; classes are decided on rank taxids. (b) The ten bacterial genera contributing the most congeneric pairs of distinct species; over genome pairs the ranking is led by the same genus.

| Stratum | Genomes | Species | | Genera | Pairs | Same strain | Same species | Congeneric | | Inter-genus | Base rate |
| --- | --- | --- | --- | --- | --- | --- | --- | --- | --- | --- | --- |
| All prokaryotes | 30,209 | 21,639 | | 4,204 | 456,276,736 | 1,745 | 14,795 | 1,784,904 | | 454,475,292 | 255:1 |
| Bacteria | 29,195 | 20,858 | | 4,013 | 426,159,415 | 1,691 | 14,521 | 1,777,246 | | 424,365,957 | 239:1 |
| Bacteria, gold | 20,670 | 14,930 | | 3,212 | 213,614,115 | 1,169 | 9,810 | 1,244,931 | | 212,358,205 | 171:1 |
| Archaea | 1,014 | 781 | | 191 | 513,591 | 54 | 274 | 7,658 | | 505,605 | 66:1 |
| Archaea, gold | 675 | 536 | | 150 | 227,475 | 27 | 173 | 3,779 | | 223,496 | 59:1 |
| Genus | | | Species | | | Congeneric species pairs | | | % of all | | |
| *Streptomyces* | | | 775 | | | 299,925 | | | 37.5 | | |
| *Pseudomonas* | | | 379 | | | 71,631 | | | 9.0 | | |
| *Flavobacterium* | | | 322 | | | 51,681 | | | 6.5 | | |
| *Paenibacillus* | | | 312 | | | 48,516 | | | 6.1 | | |
| *Sphingomonas* | | | 183 | | | 16,653 | | | 2.1 | | |
| *Vibrio* | | | 181 | | | 16,290 | | | 2.0 | | |
| *Microbacterium* | | | 181 | | | 16,290 | | | 2.0 | | |
| *Corynebacterium* | | | 180 | | | 16,110 | | | 2.0 | | |
| *Nocardioides* | | | 168 | | | 14,028 | | | 1.8 | | |
| *Clostridium* | | | 154 | | | 11,781 | | | 1.5 | | |

**Table S14. The pairwise view by distance band.** All pairs reported by the s = 10,000 all-versus-all within the 0.40 window, which contains 99.6 % of all congeneric pairs. The Macro column is the bacterial estimate averaged over genera with at least 20 pairs in the band, with a 2,000-resample percentile bootstrap interval.

| Band | Pairs | Same species | Congeneric | Inter-genus | P(same species \| d) | P(same genus \| d) | Macro, bacteria | 95 % CI | Genera |
| --- | --- | --- | --- | --- | --- | --- | --- | --- | --- |
| < 0.05 | 21,744 | 15,993 | 5,418 | 333 | 73.55 % | 98.47 % | 98.10 % | [96.73, 99.23] | 160 |
| 0.05–0.08 | 14,708 | 430 | 14,045 | 233 | 2.92 % | 98.42 % | 95.81 % | [93.23, 97.85] | 107 |
| 0.08–0.13 | 69,567 | 52 | 68,269 | 1,246 | 0.07 % | 98.21 % | 90.63 % | [87.60, 93.32] | 240 |
| 0.13–0.15 | 106,075 | 30 | 102,119 | 3,926 | 0.03 % | 96.30 % | 80.69 % | [76.46, 84.78] | 230 |
| 0.15–0.20 | 976,322 | 17 | 756,324 | 219,981 | 0.00 % | 77.47 % | 29.73 % | [27.17, 32.23] | 836 |
| 0.20–0.25 | 2,617,840 | 10 | 465,977 | 2,151,853 | 0.00 % | 17.80 % | 7.40 % | [6.51, 8.34] | 1,953 |
| 0.25–0.40 | 97,030,052 | 6 | 365,227 | 96,664,819 | 0.00 % | 0.38 % | 0.03 % | [0.02, 0.04] | 4,012 |

**Table S15. Cumulative precision of the genus call by domain and by quality gate.** Scenario novel_species, s = 10,000.

| Stratum | Genomes with a call | d ≤ 0.05 | d ≤ 0.08 | d ≤ 0.13 | d ≤ 0.15 | d ≤ 0.20 |
| --- | --- | --- | --- | --- | --- | --- |
| Bacteria | 28,935 | 94.73 % | 95.91 % | 95.76 % | 95.13 % | 91.63 % |
| Archaea | 1,014 | **100.00 %** | **100.00 %** | 98.79 % | 98.28 % | 93.63 % |
| Bacteria, CheckM gate | 20,687 | 95.41 % | 96.51 % | 96.33 % | 95.78 % | 91.95 % |
| Bacteria, NCBI ANI check | 28,321 | 97.69 % | 97.30 % | 96.43 % | 95.62 % | 91.93 % |
| Bacteria, both (gold) | 20,251 | 97.87 % | 97.65 % | 96.94 % | 96.28 % | 92.26 % |
| Archaea, both (gold) | 667 | 100.00 % | 100.00 % | 98.87 % | 98.11 % | 92.09 % |

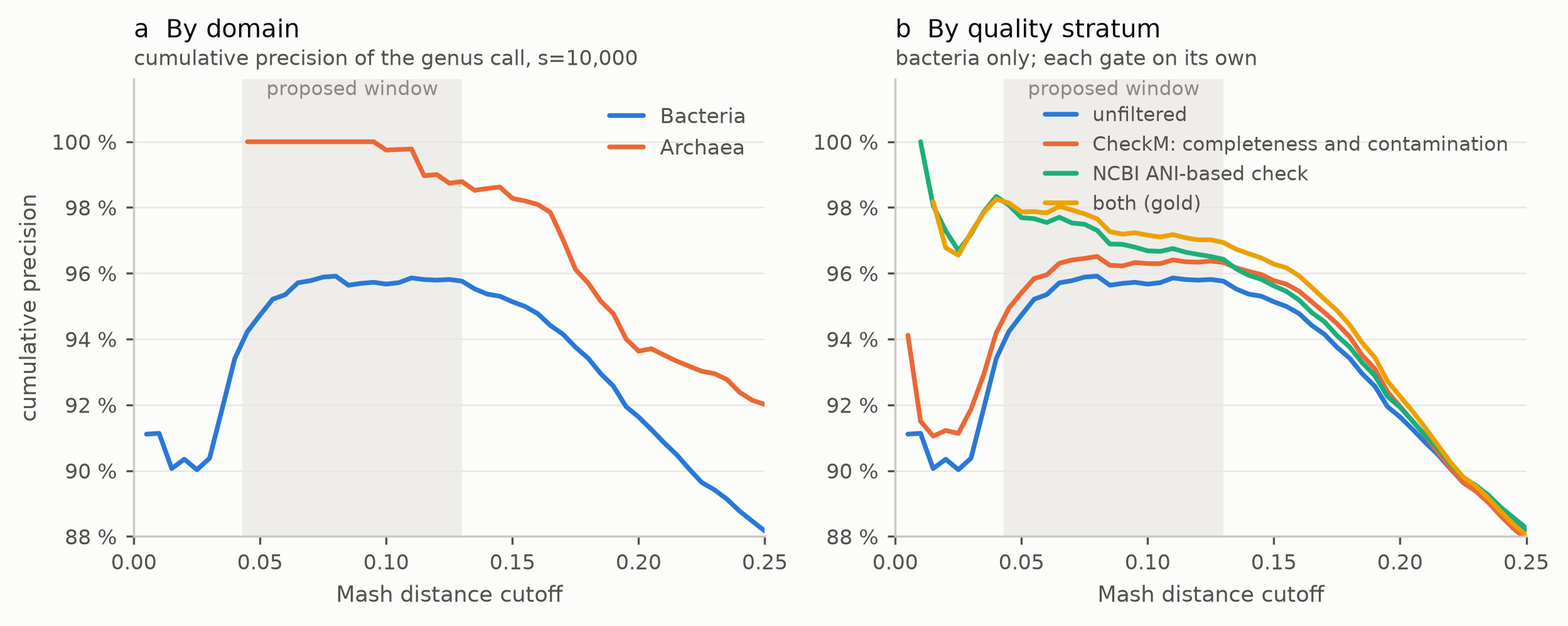

**Figure S1. Domain and quality strata.** (a) Cumulative precision of the genus call for bacteria and for archaea. (b) The same curve for bacteria under each quality gate applied on its own. Curves start where a hundred calls stand behind them; the shaded band is the proposed genus window.

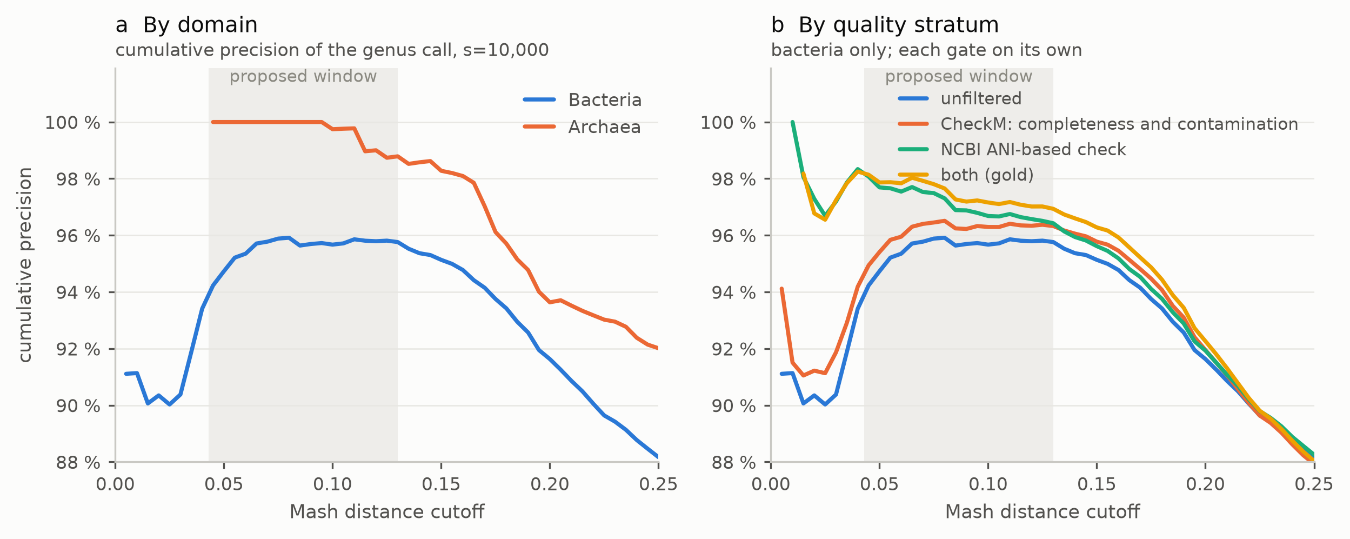
